# Host genotype shapes volatile-mediated bacterial assembly across nematode-induced shifts in the tomato root volatilome

**DOI:** 10.64898/2026.12.03.771129

**Authors:** Iván Astudillo-Estévez, Muhammad Syamsu Rizaludin, Stalin Sarango-Flores, Deborah Cornado, José Lozano-Torres, Jos M. Raaijmakers, Pieter van ‘t Hof

**Affiliations:** Instituto de Microbiología, Colegio de Ciencias Biológicas y Ambientales, Universidad San Francisco de Quito (USFQ), Quito, Ecuador; Department of Microbial Ecology, Netherlands Institute of Ecology (NIOO-KNAW), 6708 PB Wageningen, The Netherlands; Galápagos Science Center, Universidad San Francisco de Quito, San Cristóbal, Galápagos, Ecuador; Laboratory of Nematology, Wageningen University & Research, Wageningen 6708 PB, The Netherlands

**Author notes:** corresponding author: Pieter van ‘t Hof, Instituto de microbiología, Universidad San Francisco de Quito, Diego de Robles y Vía Interoceánica, Cumbayá, Quito 170901, Ecuador.

**Keywords:** root volatiles, rhizosphere ecology, microbial community assembly, plant domestication, Solanum spp., Meloidogyne incognita, cry-for-help

## Abstract

Root-emitted volatile organic compounds (rVOCs) are increasingly recognised as mediators of belowground plant-microbe interactions, yet whether biotic stress reshapes rVOC-mediated bacterial community assembly remains poorly resolved. We hypothesised that wild and domesticated tomato genotypes emit distinct rVOC profiles, that root-knot nematode infection further modifies these profiles in a genotype-dependent manner, and that these changes are associated with distinct bacterial assemblages. Using a belowground olfactometer that physically separates roots from a soil compartment, we profiled the rVOCs of the Galápagos endemic *Solanum cheesmaniae* and of domesticated *Solanum lycopersicum* by GC/Q-TOF-MS following infection with the root-knot nematode *Meloidogyne incognita* and characterised the bacterial communities establishing in the volatile-exposed soil by 16S rRNA gene amplicon sequencing. Host genotype accounted for the largest fraction of volatilome variation, and infection altered rVOC composition in a genotype-dependent manner, amplifying the chemical divergence between the two species. By contrast, bacterial richness, diversity, and community composition in the volatile-exposed compartment were primarily structured by genotype, whereas infection status had no detectable effect. Volatile-mediated bacterial assembly therefore appears to be a comparatively stable, genotype-associated trait that persists across infection-induced shifts in the root volatilome, with infection linked to taxon-level rather than whole-community changes.

**One-sentence summary:** Tomato root volatiles shape the bacterial communities that assemble in surrounding soil, with host genotype exerting a stronger influence than root-knot nematode infection.

## Introduction

Plants interact belowground with a diverse and dynamic community of microorganisms, collectively referred to as the root-associated microbiota (Cordovez *et al*. 2019; Koprivova and Kopriva, 2022). These plant-microbe interactions are mediated by a range of plant metabolites released into the rhizosphere, including water-soluble root exudates and volatile organic compounds (VOCs) (Rizaludin *et al*. 2021; Korenblum *et al*. 2022; Nakayasu *et al*. 2023; Afzal *et al*. 2025; Murata 2025). The plant volatilome, defined as the full set of VOCs emitted by a plant, is increasingly recognised for its role in belowground signalling and defence (van Dam and Bouwmeester 2016; Massalha *et al*. 2017). Recent work conceptualises these belowground chemical signals as a ‘chemical trio’ that integrates microbial VOCs, root-derived VOCs, and non-volatile root exudates that orchestrate plant-microbe interactions (Murata 2025).

VOCs are typically low-molecular-weight compounds with high vapour pressure and relatively low boiling points, allowing them to diffuse through both air– and water-filled soil pores (Pang *et al*. 2021). They encompass diverse chemical classes, including alcohols, terpenes, ketones, fatty acid derivatives and hydrocarbons, and are generally released as complex blends rather than as single compounds (Bergman *et al*. 2025). VOCs mediate not only plant-plant communication, but also the interactions between plants, microorganisms and other soil-dwelling organisms such as nematodes (Khanna *et al*. 2021; Russo *et al*. 2022). In this context, root-emitted VOCs (rVOCs) have been reported to exhibit antimicrobial properties and to influence nematode chemotaxis (Kihika *et al*. 2017; Čepulytė *et al*. 2018; Hammerbacher *et al*. 2019; Wang *et al*. 2021; Deng *et al*. 2022).

Plant-parasitic nematodes (PPNs), such as *Meloidogyne incognita* are among the most destructive soil-borne pests in global agriculture, causing significant yield losses worldwide (Calderón *et al*. 2022; Khan *et al*. 2023). PPNs induce root gall formation that disrupts water and nutrient uptake, reducing plant vigour and productivity. Infective second-stage juveniles (J2) carry chemosensory receptors that perceive chemical cues released by roots and use them to locate suitable hosts (Kihika *et al*. 2017; Khanna *et al*. 2021; Dutta *et al*. 2023). Some root metabolites attract nematodes, whereas others repel them or exert nematicidal activity, highlighting the importance of root chemistry in belowground plant defence (Sikder and Vestergård, 2020; Deng *et al*. 2022).

According to the ‘cry-for-help’ hypothesis, plants under biotic stress modify rhizosphere chemistry to recruit microbial taxa that can mitigate that stress (Bakker *et al*. 2018; Berendsen *et al*. 2018; Liu *et al*. 2021; Rizaludin *et al*. 2021). Such stress-associated shifts in microbiome composition have been documented for plants attacked by insect herbivores and necrotrophic fungal pathogens, both through soluble root exudates (Hu *et al*. 2018; Stringlis *et al*. 2018; Yuan *et al*. 2018) and through airborne volatile signals (Schulz-Bohm *et al*. 2018; Kong *et al*. 2021; Kulkarni *et al*. 2024; Rizaludin *et al*. 2025). For instance, in tomato roots responding to foliar infection by *Botrytis cinerea*, specific rVOCs including benzofuran and n-butylbenzene were associated with changes in the abundance of bacterial taxa previously linked to plant-protective functions (Rizaludin *et al*. 2025). Volatile signals can also operate across trophic levels: maize roots attacked by the rootworm *Diabrotica virgifera* emit the sesquiterpene (E)-β-caryophyllene, which attracts entomopathogenic nematodes (Rasmann *et al*. 2005). Whether plant-parasitic nematode infection triggers a similar volatile-mediated response, and whether this depends on host genotype, remains unresolved.

Domestication provides a useful contrast for addressing this question, because selection for yield and quality traits can alter root chemistry and the associated microbiota (Milla *et al*. 2015; Pérez-Jaramillo *et al*. 2016, 2017). Here, we compared the Galápagos endemic *Solanum cheesmaniae* with the domesticated tomato *Solanum lycopersicum*. A key caveat is that *S. cheesmaniae* is not the direct progenitor of cultivated tomato; therefore, our comparison represents a wild-domesticated species contrast rather than a reconstruction of domestication history.

In this study, we addressed three interconnected questions. (i) Does the root volatilome of *S. cheesmaniae* differ from that of *S. lycopersicum*, and does *M. incognita* infection reshape these rVOC profiles? (ii) What are the effects of host genotype and nematode infection on the composition of the soil bacterial community that assembles in response to root volatiles? (iii) Which volatiles are associated with genotype– and infection-related differences in bacterial community composition? To answer these questions, we used a controlled belowground olfactometer that physically separates tomato roots from a soil compartment, so that soil bacteria are exposed to root-derived volatiles diffusing into that compartment but not to soluble exudates or to direct root contact (**Figure 1**). We combined GC/Q-TOF-MS volatilome profiling with 16S rRNA gene amplicon sequencing to characterise both the rVOCs and the bacterial communities establishing in the volatile-exposed soil. We hypothesised that wild and domesticated tomato genotypes release distinct rVOC blends, that *M. incognita* infection reshapes these profiles in a genotype-dependent manner, and that these chemical differences are accompanied by shifts in bacterial community assembly in the volatile-exposed compartment.

**Figure 1.**
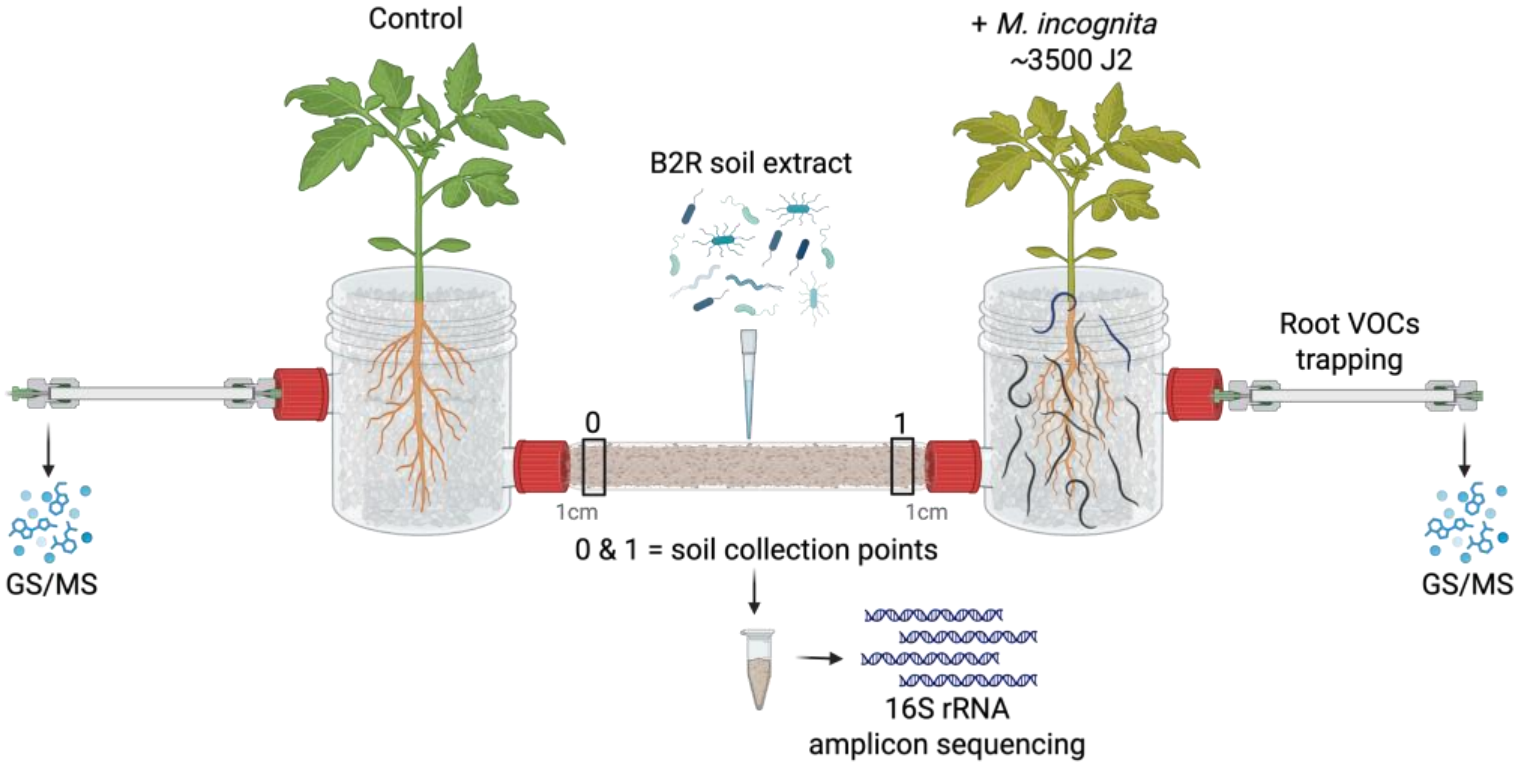
Schematic diagram of the belowground olfactometer used to assess bacterial community assembly in response to tomato root-emitted volatile organic compounds (rVOCs). Tomato plants (Solanum cheesmaniae or S. lycopersicum), with or without infection by Meloidogyne incognita, were grown in the glass bottles and connected by a 12 cm rectangular glass tube containing gamma-sterilised B2R greenhouse soil. The connector provides an airspace that allows diffusion of rVOCs while preventing direct root contact and microbial transfer. A 50 µL aliquot of microbial inoculum extracted from the same live B2R soil was pipetted into the centre of the connector tube. rVOCs were collected overnight (16 h) by passive trapping on HiSorb probes.

## Materials and methods

### Belowground olfactometer design

To assess the assembly of soil bacterial communities in response to root volatiles emitted at a distance, we used a belowground glass olfactometer adapted from the design of Schulz-Bohm *et al*. (2018) (**Figure 1**; Coelen Glastechniek, Cuijk, The Netherlands), conceptually related to other non-invasive soil-based systems developed for sampling tomato root volatiles (Gulati *et al*. 2020). The system consists of a rectangular glass tube (12 cm length × 1.5 cm height) connected at both ends to two modified flat-bottomed glass bottles (100 mL capacity). These bottles contained either gamma-sterilised river sand only or gamma-sterilised river sand planted with a tomato seedling. The rectangular glass tube has a top opening through which it is filled with gamma-sterilised soil and microbial inoculum, and which is subsequently sealed with a glass cover and secured with Parafilm to prevent airborne microbial contamination. Both ends of the glass tube carry threaded fittings that connect to the glass bottles through screw-thread adapter couplings with integral PTFE-faced silicone seals (DURAN Group GmbH, Wertheim/Main, Germany). Each connection includes a cylindrical linking segment (4.5 cm length, 1.3 cm diameter) that creates an airspace allowing diffusion of root-emitted volatiles from the bottles into the soil-filled tube. To prevent physical transfer of fungal hyphae, spores or bacterial cells between the inoculated soil and the plant roots, a nylon membrane with a 1 µm pore size (Plastok Associates Ltd, Birkenhead, UK) was fitted within each connector.

### Plant material and growth conditions

*Solanum lycopersicum* cv. Moneymaker and *S. cheesmaniae* (accession number: CGN15916; provided by the Center for Genetic Resources, the Netherlands, Wageningen University & Research) were used. Seeds of both tomato genotypes were surface sterilised by sequential immersion in 70% (v/v) ethanol for 2 min and 1.5% (v/v) sodium hypochlorite for 15 min, followed by three rinses with equal volumes of sterile demineralised water. Sterile seeds were sown in Petri dishes containing half-strength Murashige and Skoog (MS) medium (1% agar, pH 5.7). Plates were incubated at 25°C in the dark for 4 days until germination.

Germinated seedlings were subsequently transferred to autoclaved river sand with an initial moisture content of 20% (v/w) contained in heat-sterilised glass assemblies of the olfactometer system. To maintain sterile conditions, the assembled olfactometers were placed inside UV-sterilised transparent plastic boxes and situated in a Microclima MC1750E plant growth chamber (Snijders Scientific B.V., Tilburg, The Netherlands) at 23°C, 76% relative humidity, and a 16 h light/8 h dark photoperiod (400 µmol m^−2^ s^−1^ PAR). Plants were watered periodically with 20 mL of half-strength Hoagland solution in a laminar flow cabinet for six weeks, until they reached the fourth to fifth true-leaf stage, at which point they were used for nematode inoculation.

### Nematode inoculum preparation

*M. incognita*-infected roots were provided by the Laboratory of Nematology (Wageningen University & Research). Roots were rinsed with tap water, incubated in sodium hypochlorite solution (0.05% v/v) for 3 min and rinsed again with tap water. To collect egg masses and allow hatching of second-stage juveniles (J2), roots were placed on a 25 μm sieve partially submerged in sterile tap water for 4 days at room temperature. Hatched J2s were purified by centrifugation on a sucrose gradient (70% w/v), and surface sterilised in a solution containing HgCl_2_ (0.8% w/v), NaN_3_ (1% w/v), and Triton X-100 (0.4% v/v) under agitation for 20 min, then washed three times in sterile tap water. For nematode quantification and inoculation, juveniles were resuspended in a sterile 0.7% Gelrite solution (Duchefa Biochemie, Haarlem, The Netherlands).

### Nematode inoculation and assessment of infection

Six-week-old tomato plants were inoculated with 3000 J2s per plant, applied as three consecutive 1 mL aliquots of 1000 J2s each into the sand substrate at three sites located approximately 1.5 cm from the root zone. To promote a uniform distribution of the inoculum along the root system, the inoculation sites were placed at different depths ranging from 1 to 3 cm below the substrate surface. Inoculations were performed in a laminar flow cabinet to prevent cross-contamination. Control plants received an equal volume of sterile demineralised water without J2s. After inoculation, plants were returned to the Microclima growth chamber under the conditions described above.

Nematode infection was quantified as root galling 21 days after inoculation. Plants were carefully removed from the substrate and roots were gently rinsed under running tap water to remove adhering sand. The total number of galls per root system was determined by visual inspection under a stereomicroscope. To account for variation in root system size, gall counts were normalised by root dry weight. Roots were dried at 60°C for 96 h and galling was expressed as the number of galls per gram of dry root biomass.

### Soil microbial inoculum

The microbial inoculum was extracted from B2R greenhouse soil collected from a tomato seed production facility in South Holland, The Netherlands (51°57’47” N, 4°12’16” E; collected in June 2017). The soil had been air-dried, sieved through a 2 mm mesh and stored in the dark at room temperature until use. To prepare the inoculum, 5 g of soil was mixed with 20 mL of 10 mM MgSO_4_ buffer (pH 6.5) and vortexed at maximum speed for 5 min. The resulting suspension was filtered through sterile Miracloth to remove larger debris and obtain a homogeneous solution. The filtrate was centrifuged at 150 × *g* for 2 min to sediment remaining particles. The supernatant was transferred to a new tube and centrifuged at 5500 × *g* for 5 min, and the pellet was then resuspended in 5 mL MgSO_4_ buffer. This suspension is hereafter referred to as the soil microbial inoculum. Viable bacterial load was estimated by plating 100 µL aliquots on tryptone soy agar, and the inoculum was adjusted to 10^7^ CFU mL^-1^ before use.

### Experimental design and olfactometer assembly

The experiment followed a completely randomised design with two tomato genotypes (*S. cheesmaniae* and *S. lycopersicum*) and two infection treatments (*M. incognita*-inoculated and non-inoculated), with four biological replicates per genotype × infection combination. This resulted in 16 plant-containing experimental units. In addition, two substrate-only control treatments (sterile sand alone and sterile sand inoculated with *M. incognita*) were included, with three replicates each. Overall, the experiment comprised six treatment groups and 22 experimental units.

Seven days after nematode inoculation, each rectangular glass column connecting two glass bottles was filled with 20 g of sterilised greenhouse soil adjusted to 20% water content (w/w). A 50 µL aliquot of the soil microbial inoculum was then pipetted into the centre of the soil compartment in each rectangular column. Columns were sealed with glass covers, secured with Parafilm and wrapped in aluminium foil to prevent light exposure and volatile leakage. Screw-cap adapters were attached to both ends of the columns to connect them to the glass assemblies. One end of each soil-filled column was connected to a bottle containing a non-infected tomato plant, while the opposite end was connected to a bottle containing a nematode-infected tomato plant. The assembled olfactometer systems were wrapped in aluminium foil and placed on levelled racks to ensure a fully horizontal position of the rectangular columns, and were kept in the Microclima growth chamber under the conditions described above. Two olfactometer configurations were established: (i) nematode-infected versus non-infected tomato plants, and (ii) unplanted sterile sand with nematodes versus unplanted sterile sand without nematodes. The connecting column was filled with soil adjusted to 20% water content (w/w), so that gas-phase diffusion between compartments was constrained by both the soil matrix and the presence of water-filled pores. After 21 days, olfactometers were disassembled and the rectangular tubes were opened under sterile conditions in a laminar flow cabinet. Soil was sampled from each tube 1 cm from each connector (**Figure 1**) to capture the volatile signal of the adjacent bottle, for DNA extraction and subsequent 16S rRNA gene amplicon sequencing. Soil samples were stored at –80°C until further processing.

### Root volatile measurement and profiling

rVOCs were collected using a passive trapping approach with HiSorb probes (Markes International Ltd., Llantrisant, UK), 20 days after nematode inoculation. Prior to use, the HiSorb probes were preconditioned at 280°C for 1 hour in a U-CTE microchamber/thermal extractor (Markes International Ltd., Llantrisant, UK) and then inserted into clean metal holders equipped with screw caps at both ends. Volatile collection was performed for each treatment, with sterile sand included as a control to account for non-root-derived volatiles. For VOCs sampling, a metal holder containing a HiSorb probe was inserted into the root headspace via a screw cap adapter connected to the outlet at the bottom of the glass bottle (**Figure 1**). Volatiles were passively trapped overnight (16 h), after which the traps were retrieved, capped, and stored at room temperature until analysis.

Trapped VOCs were analysed by gas chromatography coupled to quadrupole time-of-flight mass spectrometry (GC/Q-TOF), following the protocol by Lee Diaz *et al*. (2022). Briefly, VOCs trapped in the HiSorb material were thermally desorbed using a thermal desorption unit (Unity TD-100, Markes International, Llantrisant, UK) with helium as carrier gas at 240°C for 8 min. The released volatiles were transferred to a GC/Q-TOF system (Agilent 7890B GC and Agilent 7200 Q-TOF, Santa Clara, CA, USA) and separated on a DBms ultra-inert column (Agilent Technologies, Inc., Santa Clara, CA, USA) using a constant carrier gas flow of 1.2 mL min^-1^. Mass spectrometric detection was performed in electron ionisation (EI) mode at 70 eV, with a source temperature of 230°C. Data were acquired in full-scan mode over a mass range of m/z 30-400 at 4 scans s^-1^, using 2 GHz extended dynamic range. Raw data (.D format) were converted to content definition files (.cdf) using AIA Translator 7.04 (Agilent Technologies, Santa Clara, CA, USA) and imported into MZmine 2.53 software (Pluskal *et al*. 2010) for mass feature extraction. The Automated Data Analysis Pipeline (ADAP) algorithm was applied for chromatogram construction, peak detection, spectral deconvolution, and mass feature alignment (Du *et al*. 2020) (detailed parameters are provided in **Supplementary Table S1**). Resulting mass features were filtered to remove duplicate peaks, blank-derived signals (HiSorb on sand-only system blanks) and column-bleed or silica-derived fragments prior to statistical analysis. Compound identification was based on (i) Kováts retention indices (RI) calculated from a C8-C20 alkane series and compared with the NIST RI database (Babushok *et al*. 2011) and (ii) mass-spectral matching against the NIST 17 library (match score > 70%). In the absence of authentic standards, annotated compounds correspond to Metabolomics Standards Initiative confidence level 2, i.e. putatively annotated compounds, whereas features without a library match are reported as unknowns (Sumner et al. 2007).

### DNA extraction, 16S rRNA gene amplicon sequencing and bioinformatics

A 250 mg subsample of soil collected from the olfactometer systems (**Figure 1**) was subjected to DNA extraction using the DNeasy PowerSoil Pro kit (Qiagen, Hilden, Germany), according to the manufacturer’s instructions. The quality of the extracted DNA was checked using a NanoDrop One spectrophotometer (Thermo Fisher Scientific, Waltham, MA, USA). Amplicon library preparation and sequencing were performed by Génome Québec (Montréal, Canada). Briefly, the V3-V4 hypervariable regions of the bacterial 16S rRNA gene were amplified using the primer pair 341F (5’-CCTACGGGNGGCWGCAG-3’) and 805R (5’-GACTACHVGGGTATCTAATCC-3’). Amplicons were purified, normalised, and sequenced on an Illumina NextSeq 2000 platform (Illumina, San Diego, CA, USA) with paired-end reads (2 × 300 bp). Raw paired-end reads were demultiplexed and processed into amplicon sequence variants (ASVs) using the DADA2 pipeline (Callahan *et al*. 2016) implemented in RStudio (version 2025.09.0+387). Primer sequences were removed using Cutadapt v3.4. Quality filtering, error rate learning, denoising, merging of paired-end reads and chimera removal were performed following standard DADA2 workflows. Taxonomic assignment of ASVs was conducted using the SILVA reference database v138.1 (Quast *et al*. 2013). The resulting ASV table, taxonomy and sample metadata were integrated into a phyloseq object (phyloseq v1.42; McMurdie and Holmes, 2013). ASVs classified as Eukaryota, Archaea, mitochondria or chloroplasts were removed prior to downstream analyses.

### Statistical analysis

Differences in galling intensity between genotypes were tested with Welch’s *t*-test (*n* = 4 per genotype), with significance set at *P* < 0.05.

For the volatilome data, zero values were treated as missing and imputed with half the minimum non-zero intensity recorded for each compound. Intensities were log_10_-transformed and standardised (z-scores, zero mean and unit variance) before multivariate analysis. Principal component analysis (PCA) was performed on Euclidean distances of the normalised data using the vegan package (Oksanen *et al*. 2020). Differences between treatments were tested by permutational multivariate analysis of variance (PERMANOVA) with 9999 permutations, fitting genotype, infection status and their interaction. Pairwise comparisons were conducted to identify significantly different mass features between treatments, with false discovery rate (FDR) correction applied (FDR < 0.05) between treatments. Hierarchical clustering and heatmaps were used to visualise patterns of volatile compounds enriched in infected versus non-infected plants. To identify the discriminant VOCs, Partial least squares discriminant analysis (PLS-DA) was performed using the mixOmics package v 6.34.0 (Rohart *et al*. 2017). Variable Importance in Projection (VIP) scores were calculated to rank compounds contributing to group separation, and the 15 highest-ranking features were retained for visualisation. To integrate statistical ranking with biological interpretation, combined visualisations were generated, displaying VIP scores alongside heatmaps of group-mean VOC abundances. The VIP panel highlighted the relative importance of each compound, while the heatmap illustrated how these volatiles varied across treatments. Together, this approach allowed us to pinpoint key metabolites that drive differences between groups (particularly those associated with stress treatments) and to visualise their distribution patterns. Supervised PLS-DA models were additionally constructed separately for *S. lycopersicum* and *S. cheesmaniae,* and the top 15 VIP VOCs per tomato genotype were visualised as bar plots. Differential abundance analysis of individual VOCs between infected and non-infected roots of each genotype was assessed with linear models and empirical Bayes moderation in the limma package v3.66.0 (Ritchie *et al*. 2015), applied to log_10_-transformed intensities, using the treat function with a minimum two-fold change threshold. Differences in the relative abundance of individual compounds across the six treatment groups were tested by Kruskal–Wallis followed by Dunn’s post hoc test, with Benjamini-Hochberg correction for multiple testing (**Supplementary Table S2**).

For amplicon sequencing data analysis, alpha diversity metrics (Shannon and Chao1 indices) were calculated using the ‘estimate_richness’ function in the phyloseq package v1.42 (McMurdie and Holmes, 2013). Differences across treatments were tested by two-way analysis of variance (ANOVA), fitting genotype, infection status and their interaction followed by Tukey’s honestly significant difference test (HSD). Beta diversity was assessed using Principal Coordinate Analysis (PCoA) based on Bray-Curtis dissimilarity, and differences in community composition between treatments were tested by PERMANOVA with 9999 permutations, implemented in the vegan package v2.7.3 (Oksanen *et al*. 2020). Differentially abundant ASVs were identified using linear discriminant analysis effect size (LEfSe), implemented in the ‘lefser’ package v1.18.0 (Khleborodova *et al*. 2024). ASVs were considered differentially abundant when they met an LDA score threshold of 2 and *P* < 0.05. LEfSe comparisons were performed in three steps. First, each planted treatment was compared with its corresponding substrate-only control to identify ASVs preferentially enriched in the control compartments: non-infected plants of each genotype were compared with sand without nematodes (**Supplementary Figures S2 and S3**), and *M. incognita*-infected plants of each genotype were compared with sand containing nematodes (**Supplementary Figures S4 and S5**). The 13 ASVs enriched in the substrate-only controls (ASV3, ASV4, ASV24, ASV25, ASV50, ASV54, ASV56, ASV58, ASV65, ASV156, ASV206, ASV226, and ASV285) were then excluded from all subsequent comparisons. Second, genotype-level comparisons were subsequently performed within each infection status: non-infected *S. cheesmaniae* versus non-infected *S. lycopersicum* (**Supplementary Figure S6**), and infected *S. cheesmaniae* versus infected *S. lycopersicum* (**Supplementary Figure S7**). Third, infection-level comparisons were performed within each genotype: non-infected versus infected *S. cheesmaniae* (**Supplementary Figure S8**), and non-infected versus infected *S. lycopersicum* (**Supplementary Figure S9**).

To explore associations between bacterial ASVs and root VOCs, Spearman’s rank correlations were computed between LEfSe-significant ASVs and significantly differential VOCs using the corrplot package v0.95 (Wei and Simko 2024). *P*-values across the full correlation matrix were adjusted using the Benjamini-Hochberg false discovery rate procedure. Associations with FDR < 0.05 were considered primary findings, whereas associations with raw *P* < 0.05 that did not survive FDR correction were treated as exploratory. Heatmaps were generated with the pheatmap package v.1.0.12 (Kolde 2018).

## Results

### Root galling did not differ significantly between wild and domesticated tomato

Plants were inoculated with 3000 *M. incognita* J2 per plant in the olfactometer system (**Figure 1**) and root gall formation was assessed at 21 days post-inoculation. Wild *S. cheesmaniae* showed fewer galls per gram dry root than *S. lycopersicum* (mean ± SD: 176.29 ± 156.39 versus 247.59 ± 47.98), but this difference was not statistically significant (Welch’s *t*-test *P* = 0.438; **Figure 2**). Variance was considerably higher in *S. cheesmaniae,* driven by one replicate that diverged markedly from the other three. Because this value could not be attributed to any technical or methodological error, all four replicates were retained and the complete dataset was used consistently throughout. Excluding this replicate rendered the genotype difference significant (Welch’s *t*-test, *P* = 0.012; Supplementary **Figure S1**), but we interpret the effect conservatively as a non-significant trend.

**Figure 2.**
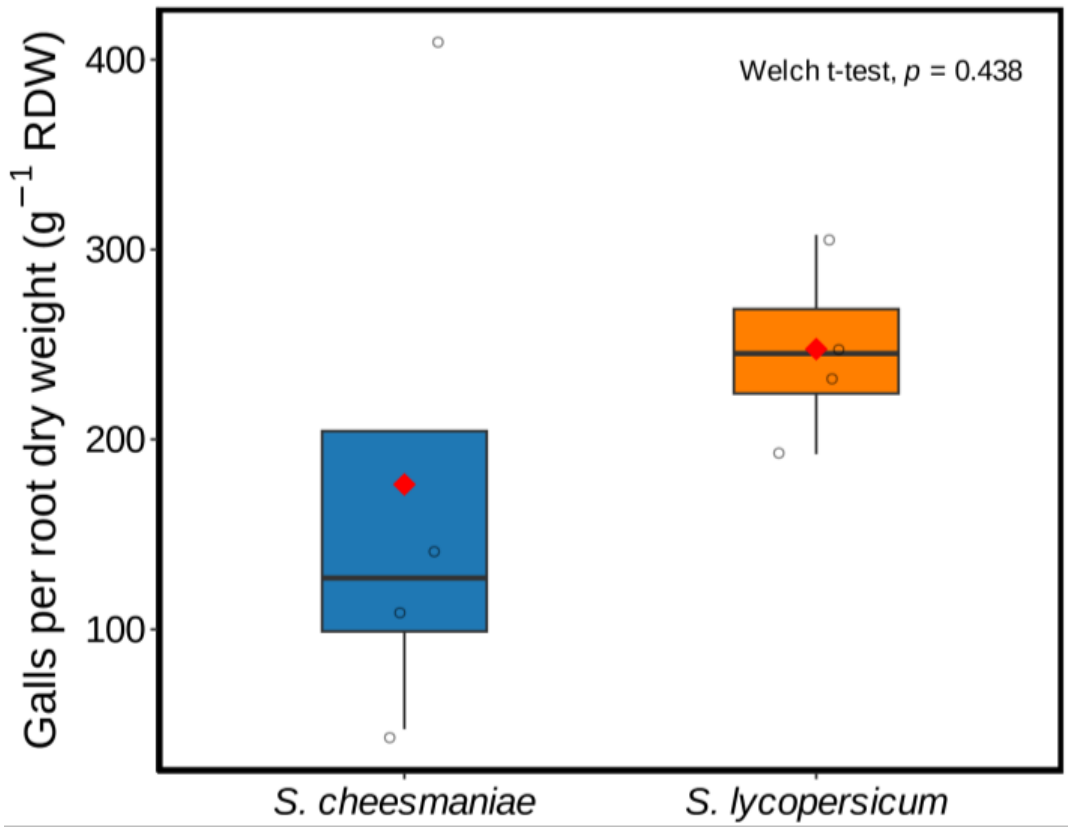
Number of root galls induced by Meloidogyne incognita on wild (Solanum cheesmaniae) and domesticated (S. lycopersicum) tomato, expressed per gram dry root biomass. The red diamond represents the mean (n = 4 per genotype).

### Host genotype and nematode infection interact to shape the tomato root volatilome

PERMANOVA on Euclidean distances of log-transformed, z-scored rVOC intensities (9999 permutations) showed that tomato genotype explained the largest fraction of variance (*R²* = 0.238, *P* = 0.0001), followed by infection status (*R²* = 0.202, *P* = 0.0001), with a significant genotype × infection interaction (*R²* = 0.163, *p* = 0.0002). In the unconstrained ordination (**Figure 3a**), samples separated more clearly by infection status along PC1 (34.9% of variance) than by genotype, whereas genotype separated along PC2 (13.1% of variance). Because principal component axes are ordered by total variance rather than by treatment effect size, this ordination pattern is not inconsistent with genotype explaining the largest single fraction of variation. Infection was associated with increased abundance of specific rVOCs classes, particularly alcohols and aldehydes (**Figure 3b**); as these data are compositional, such class-level shifts reflect changes in profile composition rather than necessarily an increase in absolute emission.

**Figure 3.**
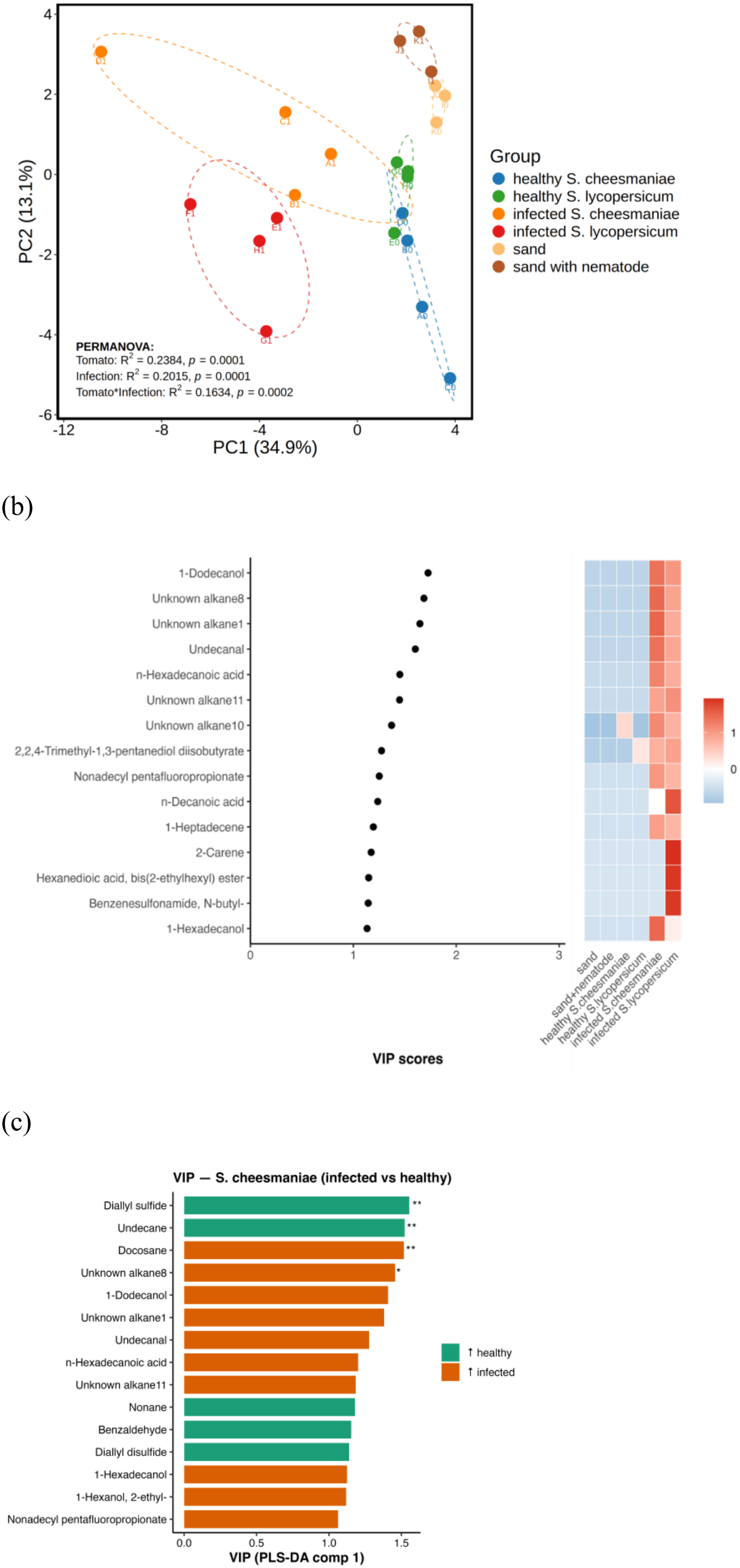
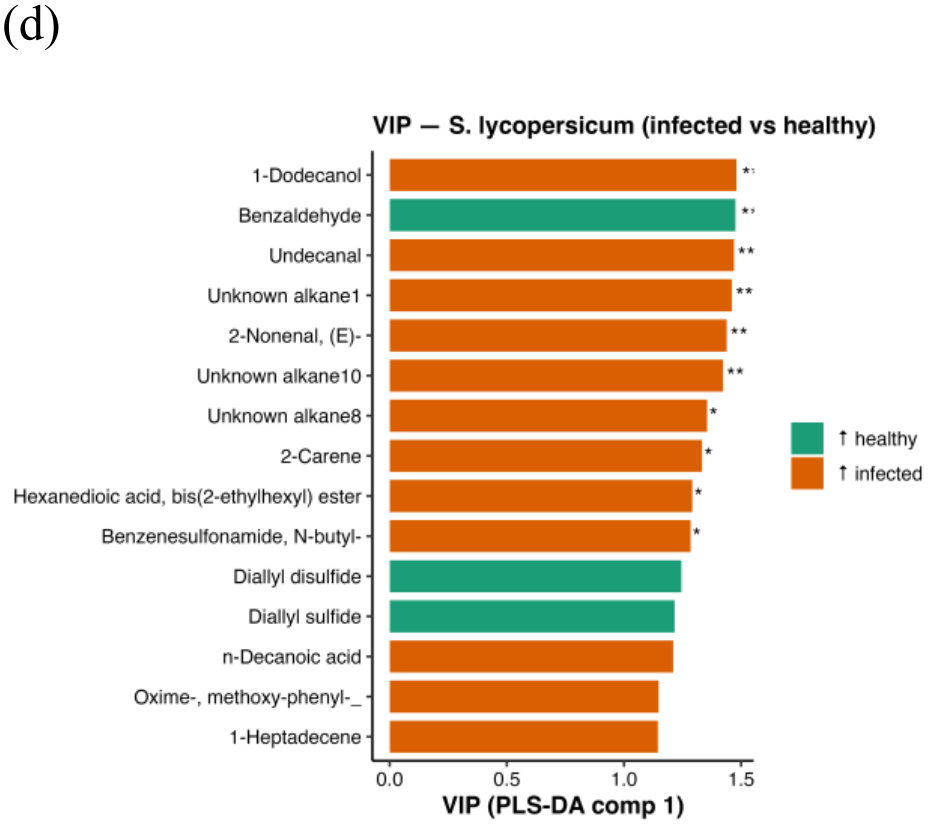
rVOC profiles of wild and domesticated tomato in response to nematode infection. (a) PCA of rVOCs collected from sand and from the roots of wild (S. cheesmaniae) and domesticated (S. lycopersicum) tomato under treatments with and without Meloidogyne incognita second-stage juveniles (J2), with PERMANOVA statistics inset. (b) Partial least squares discriminant analysis (PLS-DA) and variable importance in projection (VIP) scores for the 15 rVOCs that best discriminate among treatment groups, with a group-averaged heatmap (right) showing the relative abundance of each compound across the six treatments (sand, sand with nematodes, and non-infected and infected roots of both genotypes). (c, d) Per-genotype PLS-DA and VIP scores for the top 15 rVOCs that best discriminated infected from non-infected roots of wild S. cheesmaniae (c) and S. lycopersicum (d); compounds are labelled according to whether they were higher in non-infected (green) or infected (orange) roots. Differential abundance was assessed with the treat function of the limma package using a minimum two-fold change threshold, and P-values were adjusted by the Benjamini-Hochberg procedure, with significance defined at FDR<0.05. Asterisks indicate significance levels (*P < 0.05; **P < 0.01; ***P < 0.001).

VIP analysis identified the rVOCs that best discriminated infected from non-infected roots within each genotype. In *S. cheesmaniae* (**Figure 3c**), the top-ranked discriminants (diallyl sulfide, undecane and nonane) were higher in non-infected plants, whereas several unknown alkanes reached higher peak intensities in the infected treatment. In *S. lycopersicum* (**Figure 3d**), infection was associated with higher levels of several rVOCs, including 1-dodecanol and undecanal, whereas benzaldehyde was higher in non-infected roots. Across all six treatment groups, 32 compounds differed significantly (**Supplementary Table S2**). Nonane and undecane were recovered exclusively from non-infected *S. cheesmaniae*, whereas the terpenoids α-pinene and 2-carene were detected only in *S. lycopersicum*. Benzaldehyde and the sulfur volatiles diallyl sulfide and diallyl disulfide were present in the non-infected roots of both genotypes and fell below detection after infection, and all three were undetectable in the sand and sand-with-nematode system blanks. Diallyl sulfide was almost four times more abundant in non-infected *S. lycopersicum* than in non-infected *S. cheesmaniae* (24.3% versus 6.4% of the relative profile).

### Volatile-exposed bacterial communities differ between tomato genotypes but not with infection status

Two-way ANOVA showed that bacterial richness and diversity in the volatile-exposed soil compartment differed strongly between tomato genotypes (Chao1, *P* = 1.96 × 10^−5^; Shannon, *P* = 0.0001), but were unaffected by infection status (Chao1, *P* = 0.858; Shannon, *P* = 0.787), with no genotype × infection interaction (Chao1, *P* = 0.708; Shannon, *P* = 0.664; **Figure 4a and b**). Communities recovered after exposure to volatiles from *S. cheesmaniae* were consistently richer and more even than those recovered after exposure to *S. lycopersicum* volatiles, irrespective of infection status.

**Figure 4.**
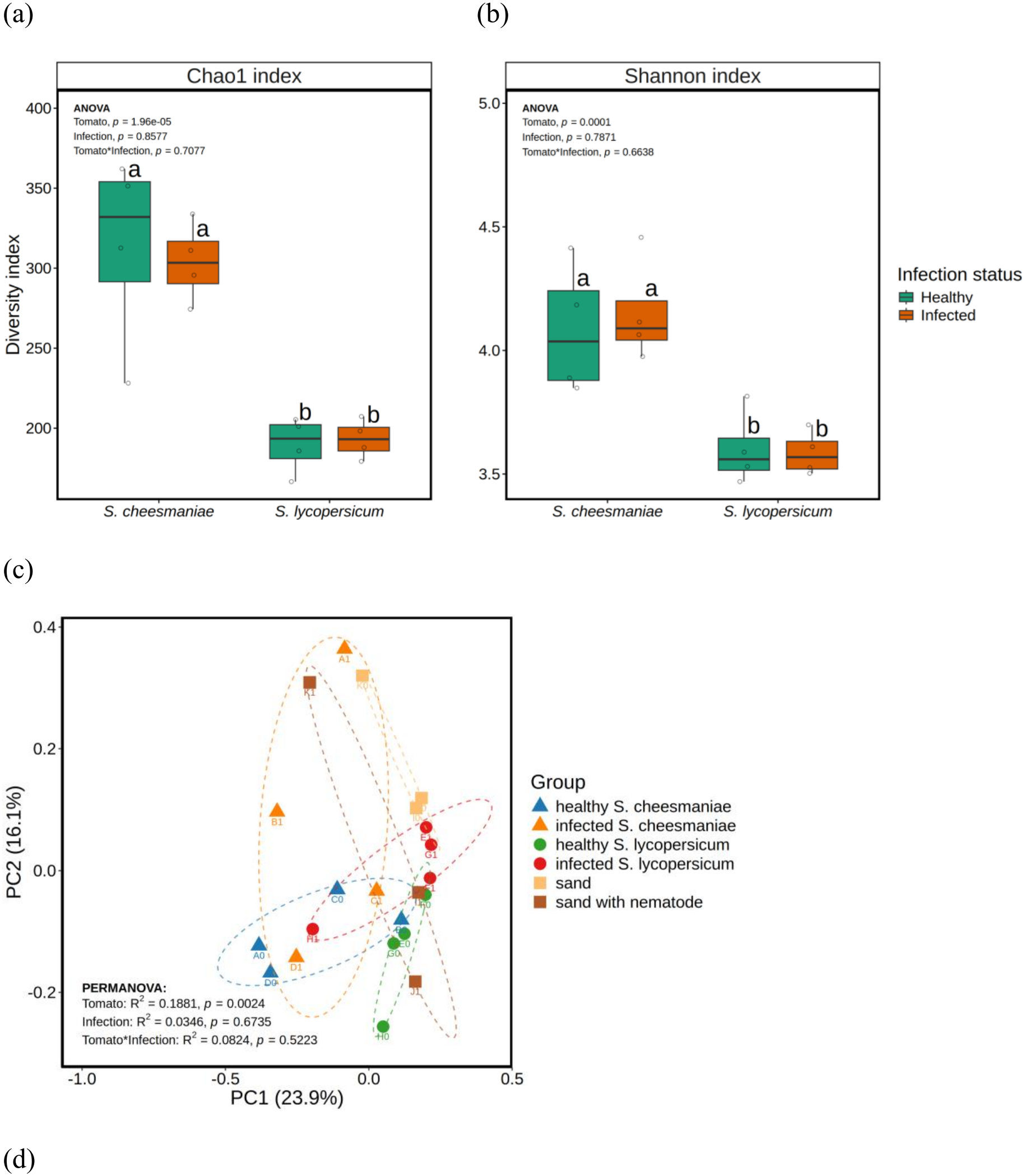
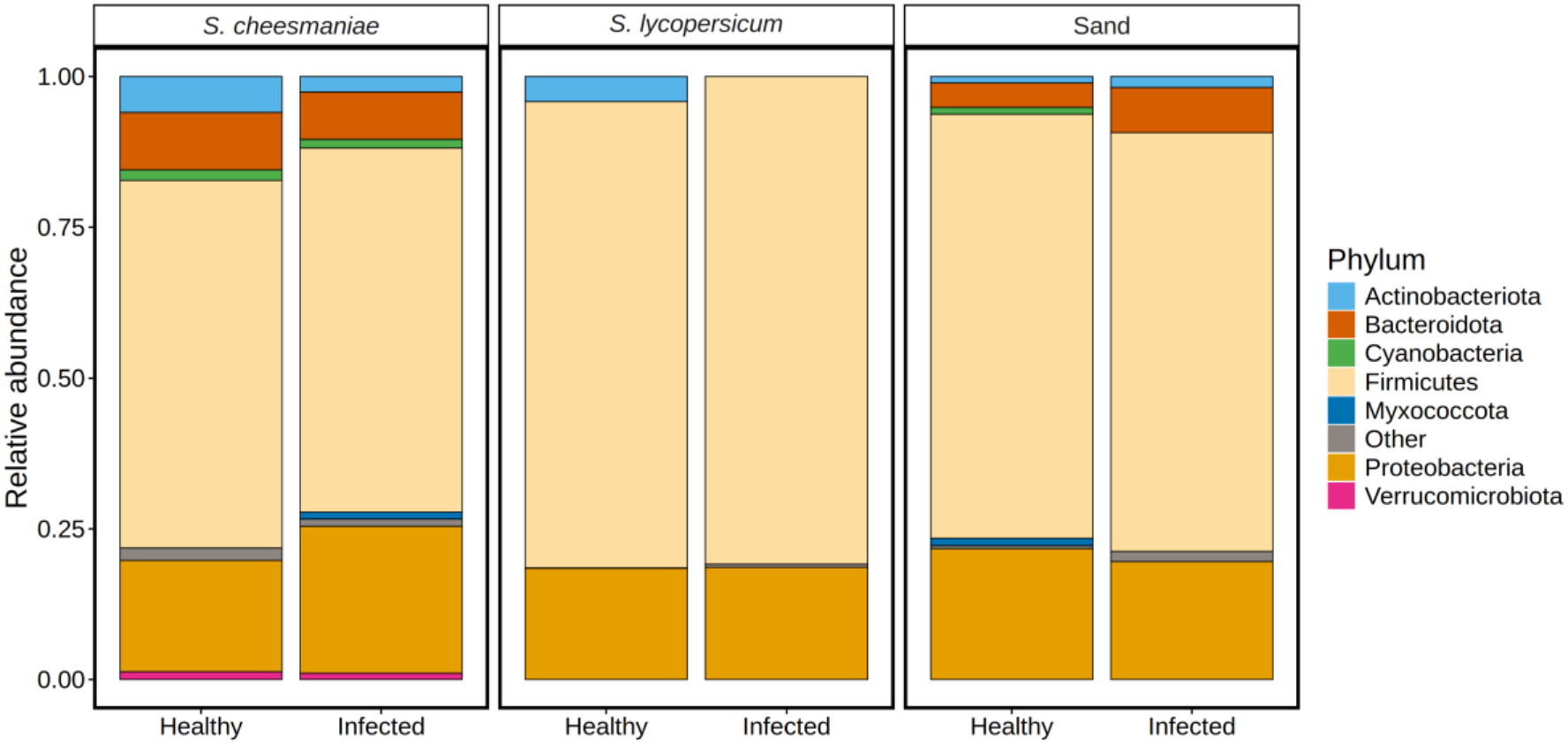
Bacterial communities assembling in the volatile-exposed soil compartment in response to root volatiles of wild S. cheesmaniae and domesticated S. lycopersicum under non-infected and Meloidogyne incognita-infected conditions. Chao1 richness (a) and Shannon diversity (b) of bacterial communities recovered from the olfactometer sampling points after exposure to root volatiles from each genotype and treatment; inset text gives two-way ANOVA results for genotype, infection status and their interaction, and boxes sharing a letter do not differ significantly (Tukey’s HSD, P<0.05). (c) PCoA of the same communities based on Bray-Curtis dissimilarity. (d) Relative abundance of recovered bacterial phyla under non-infected conditions and after root infection by M. incognita. ASVs recovered at the sampling points of the olfactometer device (Figure 1) were grouped by phylum and plotted as stacked bars; the ‘Other’ category corresponds to grouped phyla with relative abundance < 0.01.

Consistent with the alpha-diversity results, bacterial community composition in the volatile-exposed soil compartment did not differ between infected and non-infected plants (PERMANOVA on Bray-Curtis dissimilarity, *P* = 0.67), whereas it differed significantly between genotypes (PERMANOVA, *P* = 0.002; **Figure 4c**). PCoA likewise showed clearer clustering by genotype than by infection status, supporting the interpretation that bacterial communities assembling in response to root volatiles are shaped primarily by genotype-specific volatilome features, with limited influence from nematode-induced changes.

At phylum level, the assemblage recovered after exposure to *S. cheesmaniae* volatiles spanned a broader taxonomic range, including Actinobacteriota, Bacteroidota, Cyanobacteria, Firmicutes, Myxococcota, and Verrucomicrobiota, whereas the assemblage associated with *S. lycopersicum* was mainly dominated by Actinobacteriota, Firmicutes, and Proteobacteria (**Figure 4d**).

### Genotype– and infection-associated shifts in individual bacterial taxa

Differential abundance analysis (LEfSe; LDA score > 2, *P* < 0.05) identified ASVs that differed between the two tomato genotypes under both non-infected (**Supplementary Figure S6**) and *M. incognita*-infected (**Supplementary Figure S7**) conditions, after exclusion of substrate-associated ASVs. Those enriched in wild *S. cheesmaniae* (SCH) spanned a broader taxonomic range, including members of Proteobacteria, Firmicutes, Actinobacteriota, Bacteroidota and Gemmatimonadota, whereas those enriched in *S. lycopersicum* (SLY) were dominated by Firmicutes, in particular members of the genus Paenibacillus.

Within each genotype, LEfSe also identified ASVs that differed between non-infected and infected plants (**Supplementary Figures S8 and S9**). In *S. cheesmaniae*, 13 ASVs differed: eight were more abundant under non-infected conditions, including ASV21 and ASV78 (*Symbiobacterium*), ASV23 (*Eoetvoesia*), ASV64 and ASV85 (unclassified 211ds20), ASV125 (unclassified Bacillaceae), ASV623 (*Geodermatophilus*) and ASV599 (*Paenibacillus*), whereas five were more abundant under infection, namely ASV52 (*Phenylobacterium*), ASV40 (unclassified Bacillaceae), ASV518 (*Domibacillus*), ASV172 (*Cohnella*) and ASV241 (unclassified Magnetospirillaceae). In S*. lycopersicum*, nine ASVs differed: six were more abundant in non-infected plants, including ASV66 (*Brevibacillus*), ASV222 (*Paenibacillus*), ASV350 (*Cohnella*), ASV486 (unclassified Bacillaceae), ASV527 (unclassified Paenibacillaceae) and ASV312 (*Steroidobacter*), whereas ASV21 (*Symbiobacterium*), ASV42 (unclassified Bacillaceae) and ASV274 (*Brevibacillus*) were more abundant under infection. ASV21 (*Symbiobacterium*) responded in opposite directions in the two hosts, being enriched in non-infected *S. cheesmaniae* and in infected *S. lycopersicum*. These taxon-level differences occurred against a background of unchanged community richness, diversity and overall composition (**Figure 4**).

Spearman correlation analysis between significantly differential rVOCs and LEfSe-significant ASVs revealed genotype-specific associations (**Figure 5**). In *S. cheesmaniae*, docosane, which was undetectable in non-infected roots of this genotype and present after infection, was positively associated with ASV518 (*Domibacillus*) and negatively associated with ASV54 (*Brevibacillus*), and ASV313 (*Sphingopyxis*) was positively correlated with the feature annotated as unknown alkane 8. In *S. lycopersicum*, most *Paenibacillus*-assigned ASVs were negatively associated with infection-induced rVOCs (several unidentified alkanes and aromatic features), whereas *Symbiobacterium*-assigned ASVs showed positive associations with the same compounds. Benzaldehyde, which was more abundant in non-infected roots of both genotypes, was positively associated with ASV66 (*Brevibacillus*) and ASV222 (*Paenibacillus*). These correlations should be interpreted as putative associations requiring functional validation, given (i) the limited sample size, (ii) the inclusion of Level-4 unidentified features and (iii) the multiple-testing burden inherent in correlation matrices.

**Figure 5.**
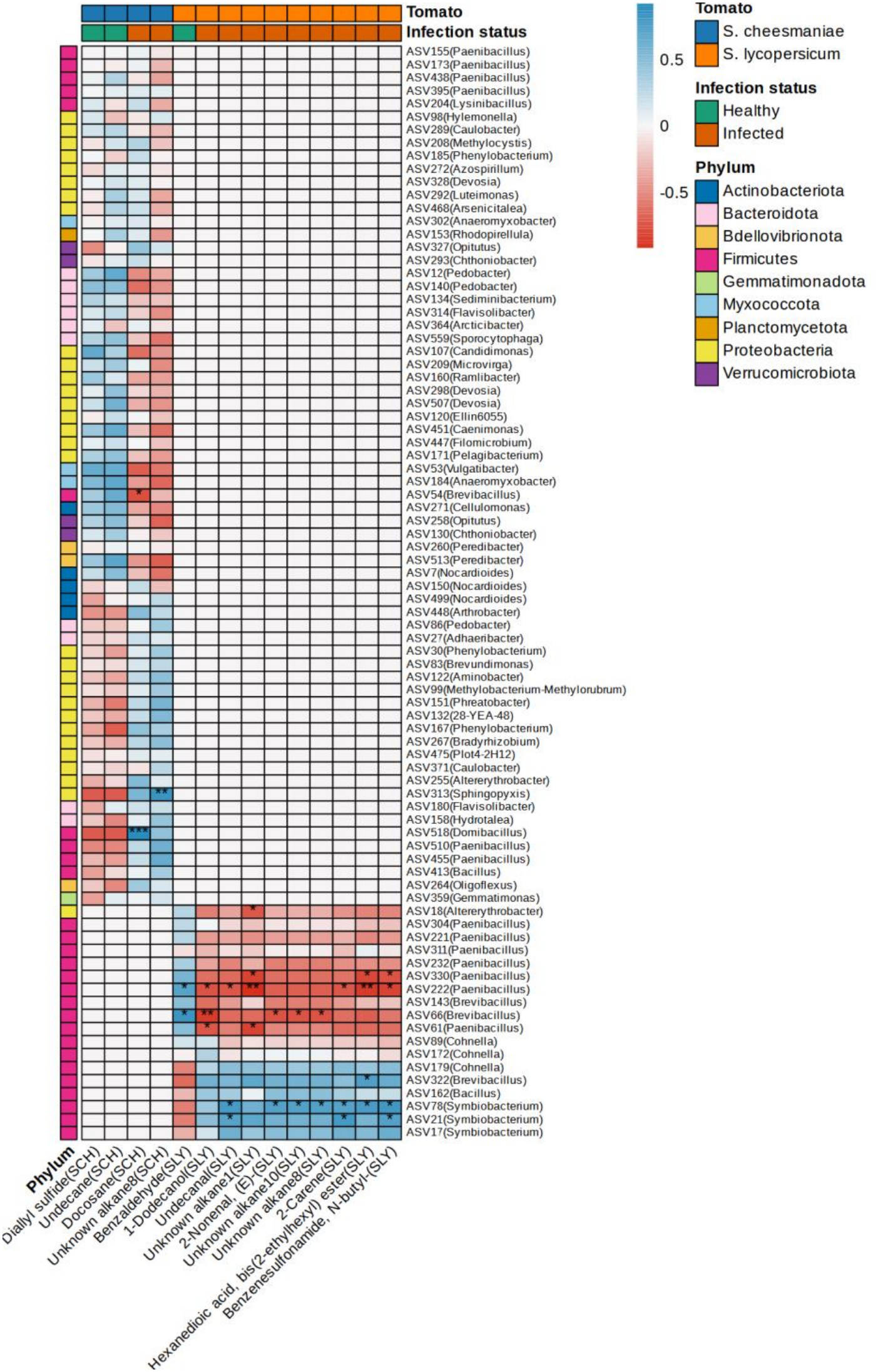
Heatmap of Spearman rank correlations between significantly differential rVOCs and LEfSe-significant ASVs (LDA score > 2, P < 0.05) in S. cheesmaniae (SCH; 66 ASVs) and S. lycopersicum (SLY; 18 ASVs) under non-infected and M. incognita-infected conditions. Spearman’s ρ is shown from blue (positive) to red (negative); asterisks indicate uncorrected P-values (*, P < 0.05; **, P < 0.01; ***, P < 0.001).

## Discussion

Wild relatives of crop species are a valuable reservoir of traits associated with resistance to soil-borne pests and pathogens (Milla *et al*. 2015; Bohra *et al*. 2022). Here, *S. cheesmaniae* developed fewer galls than the domesticated tomato, although this difference was not statistically significant in the full dataset (**Figure 2**). Given the small sample size (*n* = 4 per genotype, constrained by olfactometer availability), this observation requires confirmation with greater replication. Its direction is nevertheless compatible with the broader observation that crop wild relatives often retain pest– and disease-resistance traits, and diversity of specialised metabolites, that have been narrowed during domestication (Vosman *et al*. 2018; Singh *et al*. 2023).

Root-knot nematodes remain a major constraint for tomato production, and the efficacy of synthetic nematicides is increasingly limited by regulatory restrictions and reduced field performance (Chen *et al*. 2020). Plant-derived metabolites, including VOCs, are therefore attracting attention as candidate components of sustainable nematode-management strategies (Yang *et al*. 2022; Tomar *et al*. 2026).

Our volatilome data identify host genotype as the main axis of variation, with nematode infection exerting a secondary, genotype-dependent effect (**Figure 3a)**. The significant genotype × infection interaction indicates that infection-associated changes in rVOC composition differed between the two species. Root volatilome divergence between wild and domesticated tomato became more pronounced under infection, supporting the hypothesis that domestication may have altered inducible chemical defence responses (Milla *et al*. 2015; Pérez-Jaramillo *et al*. 2016; Paudel *et al*. 2019), although a two-genotype comparison cannot test this proposition directly.

Upon nematode infection, *S. lycopersicum* showed a broader shift in volatile composition, whereas the response of *S. cheesmaniae* was more restricted (**Figure 3b**). The two genotypes also differed in their non-infected profiles, although not in the direction initially expected. Short-chain alkanes were genotype-specific: nonane and undecane were detected in non-infected *S. cheesmaniae* but not in *S. lycopersicum* (**Supplementary Table S2**). Sulfur-containing volatiles, by contrast, characterised the non-infected roots of both species and were proportionally more abundant in *S. lycopersicum* than in *S. cheesmaniae*; for example, diallyl sulfide represented 24.3% versus 6.4% of the relative volatile profile, respectively. Both chemical classes fell below detection after infection in both genotypes. These results therefore do not support a model in which the wild species maintains a stronger constitutive sulfur-based chemical defence. Rather, they suggest that the two species differ in the identity and relative abundance of their constitutive volatiles, and that nematode infection attenuates the healthy-state volatile blend in both genotypes. Whether this attenuation reflects active metabolic reallocation, a physiological consequence of gall formation, or the compositional constraint imposed by the emergence of infection-associated compounds cannot be resolved with the present experimental design.

VIP analysis identified diallyl sulfide, undecane and nonane as candidate discriminant rVOCs that were higher in non-infected *S. cheesmaniae* (**Figure 3c**). Sulfur-containing volatiles such as diallyl sulfide and diallyl disulfide, best known from *Allium* species, have documented nematicidal activity, and garlic-derived preparations reduce nematode populations, infectivity and reproduction (Jardim *et al*. 2020; D’Addabbo *et al*. 2023). Such compounds may act both directly on nematodes and indirectly by inducing plant defence pathways, including antioxidant enzymes and defence-related transcription (Cheng *et al*. 2016). In our system, however, diallyl sulfide was more abundant in non-infected *S. lycopersicum* than in non-infected *S. cheesmaniae*, so its presence cannot by itself account for the lower gall numbers observed in the wild species. Its disappearance upon infection in both genotypes is nevertheless notable and merits direct testing with dose-controlled bioassays using standards in this olfactometer system. Undecane has likewise been linked to nematicidal and antimicrobial activity (Kassam *et al*. 2021), and its abundance differs among tomato cultivars that vary in their response to *M. incognita*, being highest in a tolerant and lowest in a resistant cultivar (Wang et al. 2023). Whether this reflects a functional role, and whether that role relates to tolerance or to resistance, remains open. Chemotaxis studies have shown that nematodes can detect and respond to root-emitted metabolites, supporting the ecological relevance of these compounds (Kihika *et al*. 2017, 2020).

In *S. lycopersicum,* nematode infection was accompanied by increases in several volatiles, including aldehydes and alcohols (**Figure 3d**). Benzaldehyde, which was more abundant in non-infected roots, has documented nematicidal and antimicrobial properties (Chavarria-Carvajal *et al*. 2001; Barros *et al*. 2019; de Paula *et al*. 2023), can disrupt nematode physiology, inhibit egg hatching and interfere with metabolic processes such as V-ATPase activity (de Paula *et al*. 2023; Meresa *et al*. 2024), and has been linked to plant defence signalling through its conversion to salicylic acid-related compounds (Park *et al*. 2007; Meresa *et al*. 2024). Benzaldehyde is sometimes reported as an analytical background signal originating from plastics or column-related artefacts. In our dataset it was undetectable in both the sand and the sand-with-nematode system blanks (**Supplementary Table S2**), which argues against a purely instrumental origin, although confirmation with an authentic standard would still be required to establish its identity unambiguously (Tholl *et al*. 2021). The same caution applies to several ester and sulfonamide features detected in infected *S. lycopersicum*, which correspond to compounds also used as plasticisers and should be verified before being interpreted as root-derived. More generally, the broader shift in the rVOC profile of infected *S. lycopersicum* may reflect a stress-associated response that did not translate into reduced susceptibility at this time point, given the higher gall counts observed in this genotype (**Figure 2**); whether it affects subsequent infection events was not tested here.

A central outcome of this study is that the bacterial assemblage establishing in the volatile-exposed soil compartment differed between tomato genotypes but not between infected and non-infected plants. This is consistent with previous work showing that host genotype shapes the composition of associated microbial communities (Edwards *et al*. 2015; Pérez-Jaramillo *et al*. 2017; Cordovez *et al*. 2021; Lee Díaz *et al*. 2022; Rizaludin *et al*. 2025). Neither richness, diversity nor composition differed with infection status, whereas clear differences were observed between *S. cheesmaniae* and *S. lycopersicum* (**Figure 4a-c**). This suggests that volatile-mediated bacterial assembly is a comparatively stable, genotype-associated trait rather than a rapid response to nematode attack, and may reflect evolutionary selection on root chemistry shaping beneficial associations (Hu *et al*. 2018; Huang *et al*. 2019; Koprivova and Kopriva 2022). Comparable findings have been reported elsewhere: some studies describe increased alpha diversity following pathogen infection, for example by *Fusarium oxysporum* f. sp. *lycopersici* (Zhou *et al*. 2021), whereas others report that pathogen effects on the microbiome are minor relative to host genotype and soil conditions (Ping *et al*. 2025), in line with our observations.

Two considerations may explain the lack of a detectable community-level infection effect. First, with four replicates per treatment combination, the design had limited power to detect modest shifts in community composition. Second, although infected and non-infected compartments were separated by a packed, moisture-controlled soil column, some volatile exchange through air-filled pores cannot be excluded and may have attenuated the contrast between compartments.

Although infection did not detectably alter bacterial richness, diversity, or overall community composition, LEfSe identified a limited number of infection-associated ASVs within each genotype (**Supplementary Figures S8 and S9**). Several of these also converged with volatile-ASV correlations. In *S. lycopersicum*, ASV66 (*Brevibacillus*) and ASV222 (*Paenibacillus*) were enriched under non-infected conditions and positively correlated with benzaldehyde, which was more abundant in non-infected roots. In *S. cheesmaniae*, ASV518 (*Domibacillus*) was enriched under infection and positively correlated with docosane, an infection-associated volatile. This convergence supports the interpretation of taxon-level volatile-associated responses, although causal attribution remains precluded by the correlative design. Most responsive ASVs belonged to spore-forming Bacillota, consistent with the desiccation-tolerant fraction expected in an air-dried soil inoculum.

*Symbiobacterium* showed host-dependent responses: ASV21 was enriched in non-infected *S. cheesmaniae* but in infected *S. lycopersicum*. The ecology of this genus in soil remains poorly characterised (Shiratori-Takano *et al*. 2014), and although the basis of this reversal is unclear, it suggests that individual taxa may track infection status in a host-dependent manner, mirroring the genotype × infection interaction observed in the volatilome.

The bacterial assemblage recovered after exposure to *S. cheesmaniae* volatiles was taxonomically broader, including Actinobacteriota, Bacteroidota and Verrucomicrobiota, than that recovered after exposure to *S. lycopersicum* volatiles (**Figure 4d**). This pattern aligns with previous reports that domestication can reduce rhizosphere microbiome diversity and alter plant-microbe interactions, potentially limiting beneficial functions such as suppression of soil-borne pathogens and pests (Pérez-Jaramillo *et al*. 2017; González *et al*. 2025; Rizaludin *et al*. 2025). Differential attraction of individual ASVs was associated with specific volatiles in a genotype-dependent manner (**Figure 5**). In *S. cheesmaniae*, diallyl sulfide and undecane were positively correlated with ASVs assigned to Bacteroidota, Proteobacteria, Firmicutes, Actinobacteriota, Myxococcota and Verrucomicrobiota, although not all these associations survived FDR correction. These groups include taxa reported to contribute to nutrient cycling and to antagonism against soil-borne pathogens and nematodes (Topalović *et al*. 2022; Pan *et al*. 2023). Conversely, docosane was negatively correlated with ASV54 (*Brevibacillus*) and positively with ASV518 (*Domibacillus*), and unknown alkane 8 was positively correlated with ASV313 (*Sphingopyxis*). If these associations reflect causal responses to volatile cues, they would be compatible with infection-associated changes in the volatile blend altering the establishment of potentially beneficial taxa; this remains to be tested directly. *Brevibacillus laterosporus* has been reported to degrade and digest nematode cuticles (Tian *et al*. 2007), whereas *Sphingopyxis* can attach to *Meloidogyne hapla* and has been linked to cellulose-degrading functions (Topalović *et al*. 2019).

In *S. lycopersicum*, benzaldehyde, which was higher in non-infected plants, was positively correlated with ASVs assigned to *Paenibacillus* and *Brevibacillus*, genera that include strains with documented roles in plant growth promotion and biocontrol (Nguyen *et al*. 2013; Ahmed *et al*. 2018). Infection-associated volatiles were negatively correlated with these taxa but positively correlated with other microbial groups, including *Symbiobacterium*, suggesting a stress-related shift in the Firmicutes recovered from the volatile-exposed compartment. Functional validation would be required before selective volatile signalling could be inferred.

Taken together, our results are consistent with a model in which the two tomato species differ systematically in the composition of their constitutive root volatilome blends and in the soil bacterial assemblages that establish in response to them, with the wild endemic *S. cheesmaniae* associated with a taxonomically more diverse assemblage. Nematode infection suppressed the healthy-state volatile blend in both species and elicited a broader set of new compounds in domesticated *S. lycopersicum* yet was accompanied only by taxon-level shifts in the bacterial community. Whether any of these features contributes to the difference in galling was not tested here. The candidate rVOCs identified in this study, particularly sulfur compounds, alkanes, and selected aldehydes, provide experimentally tractable starting points for nature-based approaches for sustainable nematode management (Afzal *et al*. 2025; Tomar *et al*. 2026), and should next be evaluated in targeted bioassays with synthetic standards, across additional soil contexts and ultimately under field conditions.

Several further considerations define the scope of these conclusions. Given the modest sample size, we emphasise the consistency of treatment-associated patterns rather than broad population-level inference. The rVOC-ASV associations are correlative and should be treated as candidate assembly patterns; targeted assays with synthetic standards will be needed to test whether individual compounds or defined blends can reproduce the observed shifts. Volatile abundances are expressed as relative values and are therefore compositional, so the apparent enrichment of some compound classes after infection partly reflects the loss of the dominant healthy-state volatiles. The microbial inoculum was obtained from an air-dried greenhouse soil collected in 2017, which provided a common and standardised microbial source across all treatments and reduced background variation between inocula. Because every treatment received the same homogenised microbial inoculum, the divergent assemblages recovered from the volatile-exposed compartment are unlikely to result from systematic differences in starting community composition and are instead consistent with differential colonisation or proliferation mediated by rVOCs. The inoculum itself was not sequenced, which prevents us from resolving the baseline source community or tracing individual ASVs from inoculum to sampling point, but the between-treatment comparisons on which our conclusions rest remain interpretable. Rather than reconstructing a complete natural rhizosphere community, this olfactometer captures the fraction of soil bacteria that respond to airborne root-derived volatile cues. By separating volatile-phase signalling from soluble root exudates and from the wider complexity of the rhizosphere, this controlled setting allowed us to isolate a volatile-mediated component of bacterial assembly. Within this framework, host genotype rather than nematode infection emerged as the main determinant of the recovered bacterial communities, with infection associated primarily with taxon-level differences rather than with broad compositional restructuring. Extending the approach to field soils and to a wider panel of wild and domesticated accessions will be necessary to establish how volatile-mediated processes contribute to rhizosphere assembly in natural settings, and whether the candidate compounds identified here can inform microbiome-based strategies for sustainable nematode management.

## Supplementary data

Supplementary data are available at FEMSEC online.

**Figure S1**. Number of root galls induced by *Meloidogyne incognita* on wild (*Solanum cheesmaniae*; n = 3) and domesticated (*S. lycopersicum*; n = 4) tomato, expressed per gram dry root biomass, after exclusion of one divergent replicate from the *S. cheesmaniae* group. The difference between species was significant by Welch’s *t*-test (*P* = 0.012). The red diamond indicates the mean.

**Figure S2**. Linear discriminant analysis effect size (LEfSe) identifying bacterial ASVs differentially enriched in the volatile-exposed soil compartment of non-infected *S. cheesmaniae* relative to non-infected sand. Positive LDA scores indicate ASVs more abundant in the non-infected *S. cheesmaniae* treatment; negative scores indicate ASVs enriched in the non-infected sand treatment. The x-axis and point size show the LDA score (log_10_), which reflects the effect size of each differentially abundant ASV.

**Figure S3**. LEfSe identifying bacterial ASVs differentially enriched in the volatile-exposed soil compartment of non-infected *S. lycopersicum* relative to non-infected sand. Positive LDA scores indicate ASVs more abundant in the non-infected *S. lycopersicum* treatment; negative scores indicate ASVs enriched in the non-infected sand treatment. The x-axis and point size show the LDA score (log_10_).

**Figure S4**. LEfSe identifying bacterial ASVs differentially enriched in the volatile-exposed soil compartment of *M. incognita*-infected *S. cheesmaniae* relative to sand with nematodes. Positive LDA scores indicate ASVs more abundant in the infected *S. cheesmaniae* treatment; negative scores indicate ASVs more abundant in the sand-with-nematode treatment. The x-axis and point size show the LDA score (log_10_).

**Figure S5**. LEfSe identifying bacterial ASVs differentially enriched in the volatile-exposed soil compartment of *M. incognita*-infected *Solanum lycopersicum* relative to sand with nematodes. Positive LDA scores indicate ASVs more abundant in the infected *S. lycopersicum* treatment; negative scores indicate ASVs more abundant in the sand-with-nematode treatment. The x-axis and point size show the LDA score (log_10_).

**Figure S6**. LEfSe identifying bacterial ASVs differentially enriched between the volatile-exposed soil compartments of non-infected *S. cheesmaniae* and non-infected *S. lycopersicum*. Positive LDA scores indicate ASVs more abundant in the non-infected S. lycopersicum treatment; negative scores indicate ASVs enriched in the non-infected S*. cheesmaniae* treatment. The x-axis and point size show the LDA score (log_10_). ASVs previously identified as enriched in the sand treatments were excluded from this comparison (ASV3, ASV4, ASV24, ASV25, ASV50, ASV54, ASV56, ASV58, ASV65, ASV156, ASV206, ASV226 and ASV285).

**Figure S7**. LEfSe identifying bacterial ASVs differentially enriched between the volatile-exposed soil compartments of *M. incognita*-infected *S. cheesmaniae* and infected *S. lycopersicum*. Positive LDA scores indicate ASVs more abundant in the infected *S. lycopersicum* treatment; negative scores indicate ASVs enriched in the infected *S. cheesmaniae* treatment. The x-axis and point size show the LDA score (log_10_). ASVs previously identified as enriched in the sand treatments were excluded from this comparison (ASV3, ASV4, ASV24, ASV25, ASV50, ASV54, ASV56, ASV58, ASV65, ASV156, ASV206, ASV226 and ASV285).

**Figure S8.** LEfSe identifying bacterial ASVs differentially enriched between the volatile-exposed soil compartments of non-infected and *M. incognita*-infected *S. cheesmaniae*. Positive LDA scores indicate ASVs more abundant in the non-infected treatment; negative scores indicate ASVs enriched in the *M. incognita*-infected treatment. The x-axis and point size show the LDA score (log_10_). ASVs previously identified as enriched in the sand treatments were excluded from this comparison (ASV3, ASV4, ASV24, ASV25, ASV50, ASV54, ASV56, ASV58, ASV65, ASV156, ASV206, ASV226 and ASV285).

**Figure S9.** LEfSe identifying bacterial ASVs differentially enriched between the volatile-exposed soil compartments of non-infected and *M. incognita*-infected *S. lycopersicum*. Positive LDA scores indicate ASVs more abundant in the non-infected treatment; negative scores indicate ASVs enriched in the *M. incognita*-infected treatment. The x-axis and point size show the LDA score (log_10_). ASVs previously identified as enriched in the sand treatments were excluded from this comparison (ASV3, ASV4, ASV24, ASV25, ASV50, ASV54, ASV56, ASV58, ASV65, ASV156, ASV206, ASV226 and ASV285).

**Table S1.** Parameters used for data processing using MZmine 2.53 with the ADAP algorithm.

**Table S2**. Volatile organic compounds differing among treatments in *S. cheesmaniae* and *S. lycopersicum*. Relative abundance (%) is given as mean ± SD (*n* = 4 for plant treatments, *n* = 3 for substrate-only controls). Differences among the six treatment groups were tested by Kruskal–Wallis followed by Dunn’s post hoc test, with *P*-values corrected for multiple testing by the Benjamini-Hochberg procedure; within a row, groups sharing a letter do not differ significantly.

## Acknowledgements

We thank Hans Zweers (Netherlands Institute of Ecology, NIOO-KNAW) for technical support with the GC/Q-TOF-MS analysis of volatile samples, and Rebecca Zug (Laboratory of Carnivores) and Antonio León-Reyes (Laboratory of Agrobiotechnology), both at Universidad San Francisco de Quito (USFQ), for access to laboratory facilities and for their support. We also thank the Centre for Genetic Resources, the Netherlands (CGN), Wageningen University & Research, for providing tomato seed accessions.

## Author contributions

Iván Astudillo-Estévez (Conceptualization, Methodology, Investigation, Formal analysis, Data curation, Visualization, Writing – original draft, Writing – review and editing), Muhammad Syamsu Rizaludin (Formal analysis, Data curation, Writing – original draft, Writing – review and editing), Stalin Sarango-Flores (Formal analysis, Data curation, Writing – original draft, Writing – review and editing), Deborah Cornado (Investigation, review and editing), José Lozano-Torres (Resources, Investigation, Writing – review and editing), Jos M. Raaijmakers (Conceptualization, Funding acquisition, Project administration, Supervision, Writing – review and editing), Pieter van ‘t Hof (Conceptualization, Funding acquisition, Project administration, Supervision, Writing – review and editing).

## Data availability

The 16S rRNA gene amplicon sequencing data generated in this study have been deposited in the NCBI Sequence Read Archive under BioProject accession PRJNA1507468 and will be publicly released upon publication. Any additional data are available from the corresponding author on reasonable request.

## References

1. Afzal MR, Naz M, Yu Y et al. Root exudates: the rhizospheric frontier for advancing sustainable plant protection. Resour Environ Sustain 2025;21:100249.

2. Ahmed AI, Omer AM, Ibrahim AI et al. Brevibacillus spp. in agroecology: the beneficial impacts in biocontrol of plant pathogens and soil bioremediation. Fungal Genom Biol 2018;8:1–5.

3. [dataset] Astudillo-Estévez I, Rizaludin MS, Sarango-Flores S et al., 2026, [ADD DATASET TITLE AS REGISTERED IN SRA], NCBI Sequence Read Archive, PRJNA1507468.

4. Babushok VI, Linstrom PJ, Zenkevich IG. Retention indices for frequently reported compounds of plant essential oils. J Phys Chem Ref Data 2011;40:043101.

5. Bakker PAHM, Pieterse CMJ, de Jonge R et al. The soil-borne legacy. Cell 2018;172:1178–80.

6. Barros AF, Campos VP, de Oliveira DF et al. Activities of essential oils from three Brazilian plants and benzaldehyde analogues against Meloidogyne incognita. Nematology 2019;21:1081–9.

7. Berendsen RL, Vismans G, Yu K et al. Disease-induced assemblage of a plant-beneficial bacterial consortium. ISME J 2018;12:1496–507.

8. Bergman ME, Huang X-Q, Baudino S et al. Plant volatile organic compounds: emission and perception in a changing world. Curr Opin Plant Biol 2025;85:102706.

9. Bohra A, Kilian B, Sivasankar S et al. Reap the crop wild relatives for breeding future crops. Trends Biotechnol 2022;40:412–31.

10. Calderón J, Miño-Castro G, Llumiquinga P et al. Distribution of Meloidogyne spp. in agricultural crops of Ecuador: a literature review (1976--2021). CABI Rev 2022, DOI: 10.1079/cabireviews202217028.

11. Callahan BJ, McMurdie PJ, Rosen MJ et al. DADA2: high-resolution sample inference from Illumina amplicon data. Nat Methods 2016;13:581–3.

12. Čepulytė R, Danquah WB, Bruening G et al. Potent attractant for root-knot nematodes in exudates from seedling root tips of two host species. Sci Rep 2018;8:10847.

13. Chavarria-Carvajal JA, Rodriguez-Kabana R, Kloepper JW et al. Changes in populations of microorganisms associated with organic amendments and benzaldehyde to control plant-parasitic nematodes. Nematropica 2001;31:165–80.

14. Chen J, Li QX, Song B. Chemical nematicides: recent research progress and outlook. J Agric Food Chem 2020;68:12175–88.

15. Cheng F, Cheng Z, Meng H et al. The garlic allelochemical diallyl disulfide affects tomato root growth by influencing cell division, phytohormone balance and expansin gene expression. Front Plant Sci 2016;7:1199.

16. Cordovez V, Dini-Andreote F, Carrión VJ et al. Ecology and evolution of plant microbiomes. Annu Rev Microbiol 2019;73:69–88.

17. Cordovez V, Rotoni C, Dini-Andreote F et al. Successive plant growth amplifies genotype-specific assembly of the tomato rhizosphere microbiome. Sci Total Environ 2021;772:144825.

18. D’Addabbo T, Ladurner E, Troccoli A. Nematicidal activity of a garlic extract formulation against the grapevine nematode Xiphinema index. Plants 2023;12:739.

19. de Paula LL, Campos VP, Terra WC et al. Effect of 4-ethylbenzaldehyde from the volatilome of Annona muricata on Meloidogyne incognita. Plant Dis 2023;107:2352–8.

20. Deng X, Wang X, Li G. Nematicidal effects of volatile organic compounds from microorganisms and plants on plant-parasitic nematodes. Microorganisms 2022;10:1201.

21. Du X, Smirnov A, Pluskal T et al. Metabolomics data preprocessing using ADAP and MZmine 2. In: Li S (ed.). Computational Methods and Data Analysis for Metabolomics. New York: Springer US, 2020, 25–48.

22. Dutta TK, Akhil VS, Dash M et al. Molecular and functional characterization of chemosensory genes from the root-knot nematode Meloidogyne graminicola. BMC Genomics 2023;24:745.

23. Edwards J, Johnson C, Santos-Medellín C et al. Structure, variation, and assembly of the root-associated microbiomes of rice. Proc Natl Acad Sci USA 2015;112:E911–20.

24. González M, Araya-Angel JP, Muñoz A et al. Genetic diversification of tomato and agricultural soil management shaped the rhizospheric microbiome of tomato (Solanum lycopersicum). Microorganisms 2025;13:1550.

25. Gulati S, Ballhausen M-B, Kulkarni P et al. A non-invasive soil-based setup to study tomato root volatiles released by healthy and infected roots. Sci Rep 2020;10:12704.

26. Hammerbacher A, Coutinho TA, Gershenzon J. Roles of plant volatiles in defence against microbial pathogens and microbial exploitation of volatiles. Plant Cell Environ 2019;42:2827–43.

27. Hu L, Robert CAM, Cadot S et al. Root exudate metabolites drive plant--soil feedbacks on growth and defense by shaping the rhizosphere microbiota. Nat Commun 2018;9:2738.

28. Huang AC, Jiang T, Liu Y-X et al. A specialized metabolic network selectively modulates Arabidopsis root microbiota. Science 2019;364:eaau6389.

29. Jardim IN, Oliveira DF, Campos VP et al. Garlic essential oil reduces the population of Meloidogyne incognita in tomato plants. Eur J Plant Pathol 2020;157:197–209.

30. Kassam R, Yadav J, Chawla G et al. Identification, characterization, and evaluation of nematophagous fungal species of Arthrobotrys and Tolypocladium for the management of Meloidogyne incognita. Front Microbiol 2021;12:790223.

31. Khan A, Khan A, Ali A et al. Root-knot nematodes (Meloidogyne spp.): biology, plant–– nematode interactions and their environmentally benign management strategies. Gesunde Pflanz 2023;75:2187–205.

32. Khanna K, Kohli SK, Ohri P et al. Plants--nematodes--microbes crosstalk within soil: a trade-off among friends or foes. Microbiol Res 2021;248:126755.

33. Khleborodova A, Gamboa-Tuz SD, Ramos M et al. lefser: implementation of metagenomic biomarker discovery tool, LEfSe, in R. Bioinformatics 2024;40:btae707.

34. Kihika R, Murungi LK, Coyne D et al. Parasitic nematode Meloidogyne incognita interactions with different Capsicum annum cultivars reveal the chemical constituents modulating root herbivory. Sci Rep 2017;7:2903.

35. Kihika R, Tchouassi DP, Ng’ang’a MM et al. Compounds associated with infection by the root-knot nematode, Meloidogyne javanica, influence the ability of infective juveniles to recognize host plants. J Agric Food Chem 2020;68:9100–9.

36. Kolde R. pheatmap: Pretty Heatmaps. R package version 1.0.12, 2018. https://github.com/raivokolde/pheatmap ([ADD DATE LAST ACCESSED]).

37. Kong HG, Song GC, Sim HJ et al. Achieving similar root microbiota composition in neighbouring plants through airborne signalling. ISME J 2021;15:397–408.

38. Koprivova A, Kopriva S. Plant secondary metabolites altering root microbiome composition and function. Curr Opin Plant Biol 2022;67:102227.

39. Korenblum E, Massalha H, Aharoni A. Plant--microbe interactions in the rhizosphere via a circular metabolic economy. Plant Cell 2022;34:3168–82.

40. Kulkarni OS, Mazumder M, Kini S et al. Volatile methyl jasmonate from roots triggers host-beneficial soil microbiome biofilms. Nat Chem Biol 2024;20:473–83.

41. Lee Díaz AS, Rizaludin MS, Zweers H et al. Exploring the volatiles released from roots of wild and domesticated tomato plants under insect attack. Molecules 2022;27:1612.

42. Liu H, Li J, Carvalhais LC et al. Evidence for the plant recruitment of beneficial microbes to suppress soil-borne pathogens. New Phytol 2021;229:2873–85.

43. Massalha H, Korenblum E, Tholl D et al. Small molecules belowground: the role of specialized metabolites in the rhizosphere. Plant J 2017;90:788–807.

44. McMurdie PJ, Holmes S. phyloseq: an R package for reproducible interactive analysis and graphics of microbiome census data. PLoS One 2013;8:e61217.

45. Meresa BK, Matthys J, Kyndt T. Biochemical defence of plants against parasitic nematodes. Plants 2024;13:2813.

46. Milla R, Osborne CP, Turcotte MM et al. Plant domestication through an ecological lens. Trends Ecol Evol 2015;30:463–9.

47. Murata J. Chemical trios in rhizosphere ecology: emerging roles of microbial volatiles, root-derived volatiles, and non-volatile root exudates in plant--soil microbe interactions. Plant Biotechnol 2025;42:203–14.

48. Nakayasu M, Takamatsu K, Yazaki K et al. Plant specialized metabolites in the rhizosphere of tomatoes: secretion and effects on microorganisms. Biosci Biotechnol Biochem 2023;87:13–20.

49. Nguyen XH, Naing KW, Lee YS et al. Antagonistic potential of Paenibacillus elgii HOA73 against the root-knot nematode, Meloidogyne incognita. Nematology 2013;15:991–1000.

50. Oksanen J, Blanchet FG, Friendly M et al. vegan: Community Ecology Package. R package version 2.5-7, 2020. https://CRAN.R-project.org/package=vegan ([ADD DATE LAST ACCESSED]). [NOTE: the Methods cite vegan v2.7.3 for the amplicon analyses; please reconcile the package version with this reference.]

51. Pan X, Raaijmakers JM, Carrión VJ. Importance of Bacteroidetes in host--microbe interactions and ecosystem functioning. Trends Microbiol 2023;31:959–71.

52. Pang Z, Chen J, Wang T et al. Linking plant secondary metabolites and plant microbiomes: a review. Front Plant Sci 2021;12:621276.

53. Park S-W, Kaimoyo E, Kumar D et al. Methyl salicylate is a critical mobile signal for plant systemic acquired resistance. Science 2007;318:113–6.

54. Paudel S, Lin P-A, Foolad MR et al. Induced plant defenses against herbivory in cultivated and wild tomato. J Chem Ecol 2019;45:693–707.

55. Pérez-Jaramillo JE, Carrión VJ, Bosse M et al. Linking rhizosphere microbiome composition of wild and domesticated Phaseolus vulgaris to genotypic and root phenotypic traits. ISME J 2017;11:2244–57.

56. Pérez-Jaramillo JE, Mendes R, Raaijmakers JM. Impact of plant domestication on rhizosphere microbiome assembly and functions. Plant Mol Biol 2016;90:635–44.

57. Ping X, Pan C, Wang Y et al. Soil type, tomato genotype, and pathogen stress shape the tomato rhizobacterial community. Agronomy 2025;15:2517.

58. Pluskal T, Castillo S, Villar-Briones A et al. MZmine 2: modular framework for processing, visualizing, and analyzing mass spectrometry-based molecular profile data. BMC Bioinformatics 2010;11:395.

59. Quast C, Pruesse E, Yilmaz P et al. The SILVA ribosomal RNA gene database project: improved data processing and web-based tools. Nucleic Acids Res 2013;41:D590–6.

60. Rasmann S, Köllner TG, Degenhardt J et al. Recruitment of entomopathogenic nematodes by insect-damaged maize roots. Nature 2005;434:732–7.

61. Ritchie ME, Phipson B, Wu D et al. limma powers differential expression analyses for RNA-sequencing and microarray studies. Nucleic Acids Res 2015;43:e47.

62. Rizaludin MS, Lee Díaz AS, Zweers H et al. Foliar infections by Botrytis cinerea modulate the tomato root volatilome and microbiome. FEMS Microbiol Ecol 2025;101:fiaf042.

63. Rizaludin MS, Stopnisek N, Raaijmakers JM et al. The chemistry of stress: understanding the ‘cry for help’ of plant roots. Metabolites 2021;11:357.

64. Rohart F, Gautier B, Singh A et al. mixOmics: an R package for ‘omics feature selection and multiple data integration. PLoS Comput Biol 2017;13:e1005752.

65. Russo A, Pollastri S, Ruocco M et al. Volatile organic compounds in the interaction between plants and beneficial microorganisms. J Plant Interact 2022;17:840–52.

66. Schulz-Bohm K, Gerards S, Hundscheid M et al. Calling from distance: attraction of soil bacteria by plant root volatiles. ISME J 2018;12:1252–62.

67. Shiratori-Takano H, Akita K, Yamada K et al. Description of Symbiobacterium ostreiconchae sp. nov., Symbiobacterium turbinis sp. nov. and Symbiobacterium terraclitae sp. nov., isolated from shellfish, emended description of the genus Symbiobacterium and proposal of Symbiobacteriaceae fam. nov. Int J Syst Evol Microbiol 2014;64:3375–83.

68. Sikder MM, Vestergård M. Impacts of root metabolites on soil nematodes. Front Plant Sci 2020;10:1792.

69. Singh DP, Bisen MS, Prabha R et al. Untargeted metabolomics of Alternaria solani-challenged wild tomato species Solanum cheesmaniae revealed key metabolite biomarkers and insight into altered metabolic pathways. Metabolites 2023;13:585.

70. Stringlis IA, Yu K, Feussner K et al. MYB72-dependent coumarin exudation shapes root microbiome assembly to promote plant health. Proc Natl Acad Sci USA 2018;115:E5213–22.

71. Sumner LW, Amberg A, Barrett D et al. Proposed minimum reporting standards for chemical analysis: Chemical Analysis Working Group (CAWG) Metabolomics Standards Initiative (MSI). Metabolomics 2007;3:211–21.

72. Tholl D, Hossain O, Weinhold A et al. Trends and applications in plant volatile sampling and analysis. Plant J 2021;106:314–25.

73. Tian B, Yang J, Zhang K-Q. Bacteria used in the biological control of plant-parasitic nematodes: populations, mechanisms of action, and future prospects. FEMS Microbiol Ecol 2007;61:197–213.

74. Tomar P, Thakur D, Kamta S et al. Integrating plant defense responses in managing nematode threats for agricultural sustainability: a review. J Nat Pestic Res 2026;15:100174.

75. Topalović O, Elhady A, Hallmann J et al. Bacteria isolated from the cuticle of plant-parasitic nematodes attached to and antagonized the root-knot nematode Meloidogyne hapla. Sci Rep 2019;9:11477.

76. Topalović O, Santos SS, Heuer H et al. Deciphering bacteria associated with a pre-parasitic stage of the root-knot nematode Meloidogyne hapla in nemato-suppressive and nemato-conducive soils. Appl Soil Ecol 2022;172:104344.

77. van Dam NM, Bouwmeester HJ. Metabolomics in the rhizosphere: tapping into belowground chemical communication. Trends Plant Sci 2016;21:256–65.

78. Vosman B, van ‘t Westende WPC, Henken B et al. Broad spectrum insect resistance and metabolites in close relatives of the cultivated tomato. Euphytica 2018;214:46.

79. Wang J, Ding Z, Bian J et al. Chemotaxis response of Meloidogyne incognita to volatiles and organic acids from root exudates. Rhizosphere 2021;17:100320.

80. Wang X, Wang C, Chen R et al. Plant genotype shapes the soil nematode community in the rhizosphere of tomatoes with different resistance to Meloidogyne incognita. Plants 2023;12:1528.

81. Wei T, Simko V. corrplot: Visualization of a Correlation Matrix. R package version 0.95, 2024. https://github.com/taiyun/corrplot ([ADD DATE LAST ACCESSED]).

82. Yang T, Xin Y, Liu T et al. Bacterial volatile-mediated suppression of root-knot nematode (Meloidogyne incognita). Plant Dis 2022;106:2068–75.

83. Yuan J, Zhao J, Wen T et al. Root exudates drive the soil-borne legacy of aboveground pathogen infection. Microbiome 2018;6:156.

84. Zhou X, Wang J-T, Wang W-H et al. Changes in bacterial and fungal microbiomes associated with tomatoes of healthy and infected by Fusarium oxysporum f. sp. lycopersici. Microb Ecol 2021;81:1004–17.

